# TileSig enables rapid atlas-scale heatmap visualization of multi-omics data

**DOI:** 10.64898/2026.12.03.771100

**Authors:** Bence Gatyás, Kolos Nemes, Alexandra Á. Benő, Gabriella Mihalekné Fűr, Nikolett Szabó, Éva Magó, Petronella Goór-Topolcsány, Lőrinc S. Pongor

## Abstract

Large omics matrices often exceed the resolution available in a heatmap. We present TileSig, an open-source Python package for producing annotated, aligned heatmaps with access from R through reticulate. TileSig combines native rendering, reusable row and column orders, and numerical aggregation within predefined groups. We evaluated PNG, PDF and SVG export and demonstrated TileSig on cancer genomics and single-cell datasets. In a fetal lung RNA benchmark of 10,000 genes and 71,752 cells, median times from loaded inputs to PNG export were 5.85 s with TileSig, 330.76 s with PyComplexHeatmap and 588.74 s with R ComplexHeatmap. In a separate fetal lung demonstration, TileSig exported aligned RNA and ATAC-derived GeneScore heatmaps in a median of 8.39 s from prepared inputs containing approximately 1.70 billion matrix entries before aggregation. These results illustrate how TileSig supports rapid, repeated visualization of large omics matrices while preserving predefined group boundaries during aggregation.

**Graphical abstract:** TileSig turns large omics matrices into aligned, annotated heatmaps and can summarize values within predefined groups. It supports continuous signal profiles, OncoPrints and dot heatmaps in Python and R workflows.

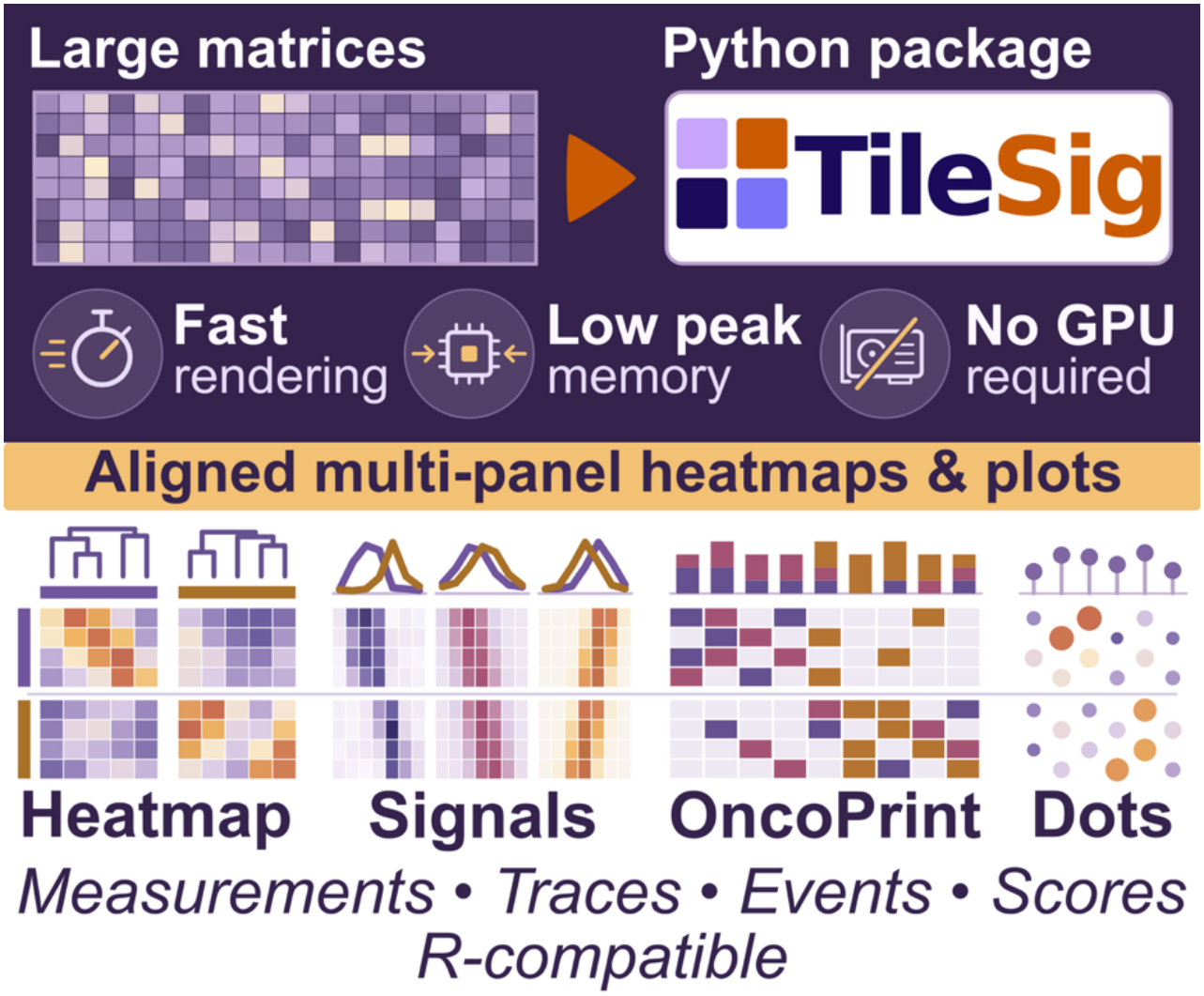

**Highlights:**

- In a 71,752-cell RNA benchmark, median times from loaded inputs to PNG export were 5.85 s with TileSig, 330.76 s with PyComplexHeatmap and 588.74 s with R ComplexHeatmap.
- In a separate fetal lung demonstration, TileSig exported aligned RNA and ATAC-derived GeneScore heatmaps in a median of 8.39 s from prepared inputs containing 1.70 billion matrix entries before aggregation.
- TileSig preserves predefined group boundaries during numerical aggregation and lets users reuse row and column orders across panels.

## Introduction

The rapid expansion of high-throughput molecular profiling technologies has enabled the characterization of biological systems at unprecedented scale and resolution. Large pan-cancer studies and single-cell atlases now routinely comprise thousands of molecular features measured across tens of thousands of samples or hundreds of thousands of individual cells^1–3^. Heatmaps remain among the most widely used visualization approaches for exploring such datasets, facilitating the identification of molecular signatures, cellular heterogeneity, and coordinated patterns across biological conditions^4–6^. However, the increasing dimensionality of molecular datasets presents a growing discrepancy between the resolution at which biological measurements are generated and the resolution at which they can be visually represented.

Several computational frameworks, including ComplexHeatmap and PyComplexHeatmap have substantially advanced biological data visualization by providing flexible annotation, clustering, and integration of heterogeneous data types^5,7^. Dedicated approaches have also been developed to accelerate large-scale heatmap visualization^8,9^. Nevertheless, visualizing increasingly large molecular matrices remains computationally demanding, particularly when integrating matrix ordering, signal aggregation, and multiple coordinated annotations. Beyond computational resource requirements, prolonged visualization times can substantially limit the use of heatmaps during exploratory data analysis. Researchers frequently generate multiple heatmaps to evaluate alternative feature selections, matrix ordering strategies, biological groupings, and molecular signatures. Reducing visualization times from minutes to seconds can therefore facilitate a more interactive analytical workflow, in which heatmaps serve not only as a means of presenting results but also as a tool for iterative exploration and hypothesis generation. Furthermore, when matrix dimensions exceed the available image resolution, individual molecular measurements can no longer be represented by individual pixels. Subsampling observations may reduce computational requirements but potentially obscure cellular heterogeneity, whereas resizing rendered images may not accurately reflect the underlying numerical signals. Although numerical aggregation is supported by existing visualization frameworks, its efficient integration with flexible matrix ordering, biological group-aware signal representation, and coordinated multi-panel visualization remains important for the exploration of atlas-scale datasets.

Here, we introduce TileSig, a high-performance heatmap visualization framework designed to facilitate rapid and iterative exploration of atlas-scale molecular datasets while addressing the computational and representational challenges associated with their visualization. TileSig integrates an optimized OpenCV-based rendering engine with resolution-aware numerical aggregation, automatic matrix ordering, metadata-driven slicing, and customizable annotations. Numerical signals are aggregated prior to color mapping while preserving predefined biological group boundaries, enabling the representation of large molecular matrices without requiring the subsampling of observations. The framework supports Python- and R-based workflows, including dense and sparse matrices and molecular profiles derived from widely used single-cell data structures such as Seurat^10^ and AnnData^11,12^. We demonstrate its applicability across pan-cancer molecular landscapes, DNA methylation-based cancer classification models, and atlas-scale single-cell transcriptomic and chromatin accessibility datasets. Comparative benchmarking further demonstrates that TileSig enables the generation of complex, publication-quality visualizations of hundreds of millions to billions of molecular measurements within seconds, facilitating rapid and iterative exploration of large-scale multi-omics data.

## Methods

### Software implementation

TileSig v0.1.1 is a Python package for constructing annotated heatmaps and composing panels with aligned row or column axes. Its native renderer uses NumPy for matrix operations and OpenCV^13^ for raster drawing and PNG encoding. PDF and SVG exports can embed a raster heatmap body while retaining vector text and annotations, or write individual cells as vector geometry. The matrix-source interface supports bounded reads from dense arrays, memory-mapped arrays, SciPy sparse matrices and backed AnnData objects.

The reference Linux environment used Python 3.12.3, NumPy 2.5.4, pandas 3.1.1, SciPy 1.18.1 and OpenCV 5.0.0 (opencv-python 5.0.0.93)^11,13–16^. PDF export used ReportLab 5.1.0. The environment also included fastcluster 1.3.0^17^ and scikit-learn 1.9.1 for clustering and AnnData 0.13.4 and h5py 3.16.0 for H5AD input.

Integration with R is provided through the reticulate^18^ package, enabling users to access the TileSig Python API directly within R workflows. Numerical matrices, data frames, and associated metadata can be transferred from R to TileSig, allowing the visualization of molecular profiles derived from established analysis frameworks. Heatmaps can be displayed directly within the RStudio graphics environment by transferring the rendered RGB image to R and displaying it using grid graphics, without requiring intermediate image files. Alternatively, figures can be exported directly in PNG, PDF, and SVG formats. This integration enables R users to access the native TileSig rendering engine while retaining their existing data preprocessing and analysis workflows.

### Automatic row and column ordering

For continuous numeric heatmaps, ordering=“auto” computes row and column permutations from the prepared matrix before clipping values to the colour limits. With neither axis split, TileSig approximates the leading two singular components using a randomized SVD approach^19^, with a Gaussian sketch of dimension min(10, nrows, ncolumns), two power iterations with QR orthogonalization and a default random seed of 42. Both sets of singular vectors are scaled by the square roots of their corresponding singular values. Related to previously described angular ordering approaches^20^, rows and columns are sorted by polar angle from a shared starting angle chosen from the lowest-density sector of the combined angular distribution. Each axis contributes equal total weight to this distribution. Matrices of effective rank below two retain input order.

With a row split, each column is assigned to the row group in which it has the highest mean. With a column split, the same rule assigns each row to a column group. With splits on both axes, TileSig computes the mean of every row-group and column-group intersection and performs maximum-weight one-to-one assignment using SciPy’s linear assignment implementation^15,21^ to maximize the sum of matched means. Matched pairs are displayed in descending order of their means, followed by unmatched groups in input order. The group-positioning step preserves the input order within each group. By default, eligible groups are then reordered by a local two-component angular SVD using the full opposite axis. Users can preserve within-group input order with within_block_order=“input”, supply explicit permutations, or request hierarchical clustering. The resulting permutations can be retrieved and reused across aligned panels.

### Resolution-aware matrix representation

To represent large numerical matrices at finite image resolutions, TileSig implements BlockMean aggregation, in which matrix values are averaged prior to color mapping. During rasterization, each matrix slice is partitioned independently to preserve predefined row and column group boundaries. For an axis comprising (L) source entries and (D) display pixels, TileSig defines (M=\min(L,D)) bins with boundaries at (\lceil iL/M\rceil), where (i=0,\ldots,M). Each resulting two-dimensional block is represented by the arithmetic mean of its constituent values, calculated using double-precision arithmetic and excluding NaNs. By default, rasterization is enabled when the longer matrix dimension exceeds 2,000 entries and the shorter exceeds 10. BlockMean is automatically applied during downsampling of eligible numerical matrices containing at least one million entries.

To facilitate the reuse of aggregated matrices across different export resolutions, TileSig provides the prepare_block_summary() function, which partitions an ordered matrix into contiguous blocks of user-defined maximum dimensions while preserving row and column group boundaries. Each block retains its original matrix index ranges, together with the mean and number of finite values, including implicit zeros in sparse matrices. Blocks containing no finite values are designated as missing. Optionally, the proportion of finite values exceeding a user-defined threshold is calculated during the same computational pass, providing a complementary representation of the underlying signal distribution.

### Analysis of single-cell data

For the fetal-lung dataset^22^ and the NSCLC multiome dataset (GSE241468)^23^, fragment files were processed using ArchR^24^. Arrow files were generated with minimum TSS enrichment of 4 and at least 1,000 fragments per cell, followed by doublet identification and removal. Dimensionality reduction was performed using iterative latent semantic indexing (LSI), followed by graph-based clustering and UMAP visualization^25^. Pseudobulk accessibility profiles were generated using published cell-type annotations, and reproducible peaks were identified using MACS3^26^. Peak sets were merged into a common genomic interval universe, and pseudobulk accessibility matrices were exported for downstream visualization.

### Benchmark timing

We benchmarked TileSig 0.1.1, PyComplexHeatmap 1.8.5 and R ComplexHeatmap 2.25.3 on one Linux host with an Intel Core i9-14900HX processor and two requested CPU threads (64Gb RAM, x86_64, Ubuntu 26.04). Each setting used three fresh worker processes on the same input.

Wall time began with the required inputs resident in memory and ended when the output file was closed. We report medians, with boxes spanning the first to third quartiles and whiskers marking the observed range. Peak-memory definitions and resource limits are specified for each workload in the Supplementary Methods.

Execution times were measured from resident, prepared input matrices to completion of image rendering and file export, excluding initial data loading and upstream data preprocessing. Benchmarks were performed in triplicates, median value was used in text and figure label, minimum and maximum ranges are shown with boxes in the supplementary figures. Benchmarks were performed on the same input matrices. Matrix ordering and numerical aggregation were included in the measured interval where specified. Peak resident set size (RSS) was recorded during the corresponding measurement interval. Benchmarks were performed on a Linux based computer [Intel Core i9-14900HX, up to 5.8 GHz, 64Gb RAM, x86_64, Ubuntu 26.04].

## Results

### TileSig enables rapid and flexible visualization of large-scale molecular datasets

To address the increasing discrepancy between molecular data dimensionality and available image resolution, we developed TileSig, a heatmap visualization framework that integrates matrix organization, flexible numerical representation, and high-performance rendering. Rather than requiring each molecular measurement to be represented by an individual pixel, TileSig allows users to adapt the representation of the underlying matrix to their analytical objectives and desired output resolution.

When molecular matrices exceed the available image resolution, TileSig provides flexible strategies for adapting their numerical representation. TileSig supports centre sampling, block-mean aggregation (BlockMean) and area-weighted averaging when downsampling numerical matrices. We compared these strategies on a 10,000 × 10,000 synthetic matrix rendered to a 2,048 × 2,048-pixel heatmap body (**FigS1A–B**). In a rescaled control that kept all values within the colour limits, numerical root-mean-square error (RMSE) against independent pixel-area means was 0.3090 for centre sampling, 0.0327 for BlockMean and below 10□^1^□ for area-weighted averaging (**FigS1C**). Median times from loaded input to PNG export were 1.10, 1.63 and 1.30 s, respectively. Relative errors for centre sampling and BlockMean varied across sinusoidal periods. To facilitate the exploration of complex molecular patterns, TileSig integrates automatic joint row and column ordering based on singular value decomposition (SVD) or group-level signal intensities when biological categories are predefined. The resulting matrix permutations can be extracted and reused across multiple panels, enabling coordinated visualization of complementary molecular measurements.

These functionalities are integrated with an optimized OpenCV-based rendering engine and a matrix-source interface supporting dense, sparse, and disk-backed data. Together with flexible annotations and raster and vector export options, TileSig enables rapid generation of coordinated, publication-quality visualizations across diverse molecular data types within R and Python workflows.

### Visualization of pan-cancer molecular landscapes and machine learning model coefficients

To demonstrate the applicability of TileSig to large-scale cancer genomics datasets, we first visualized the expression of 10,000 variable genes across 10,205 tumor profiles from 33 cancer types included in The Cancer Genome Atlas (TCGA)^27^, representing more than 100 million expression matrix entries (**Fig1A**). Genes were organized into 13 modules using TileSig, where resulting visualization revealed tumour-type-associated expression patterns and molecular similarities across cancer types. Export of the memory loaded matrix to a heatmap in PNG format was completed in 1.1s. Beyond continuous molecular measurements, TileSig supports categorical data representation, as demonstrated by an OncoPrint depicting somatic mutations in 20 cancer driver genes across matched TCGA cases harboring at least one mutation in the selected gene panel (**Fig1B**). Oncogenes and tumor suppressor genes were displayed separately, integrating mutation prevalence annotations, calculated across all 8,937 matched cases, enabled the simultaneous visualization of tumor type-associated mutation patterns and the overall frequency of individual driver gene alterations (heatmap exported to PNG in 4.84s).

**Figure 1.**
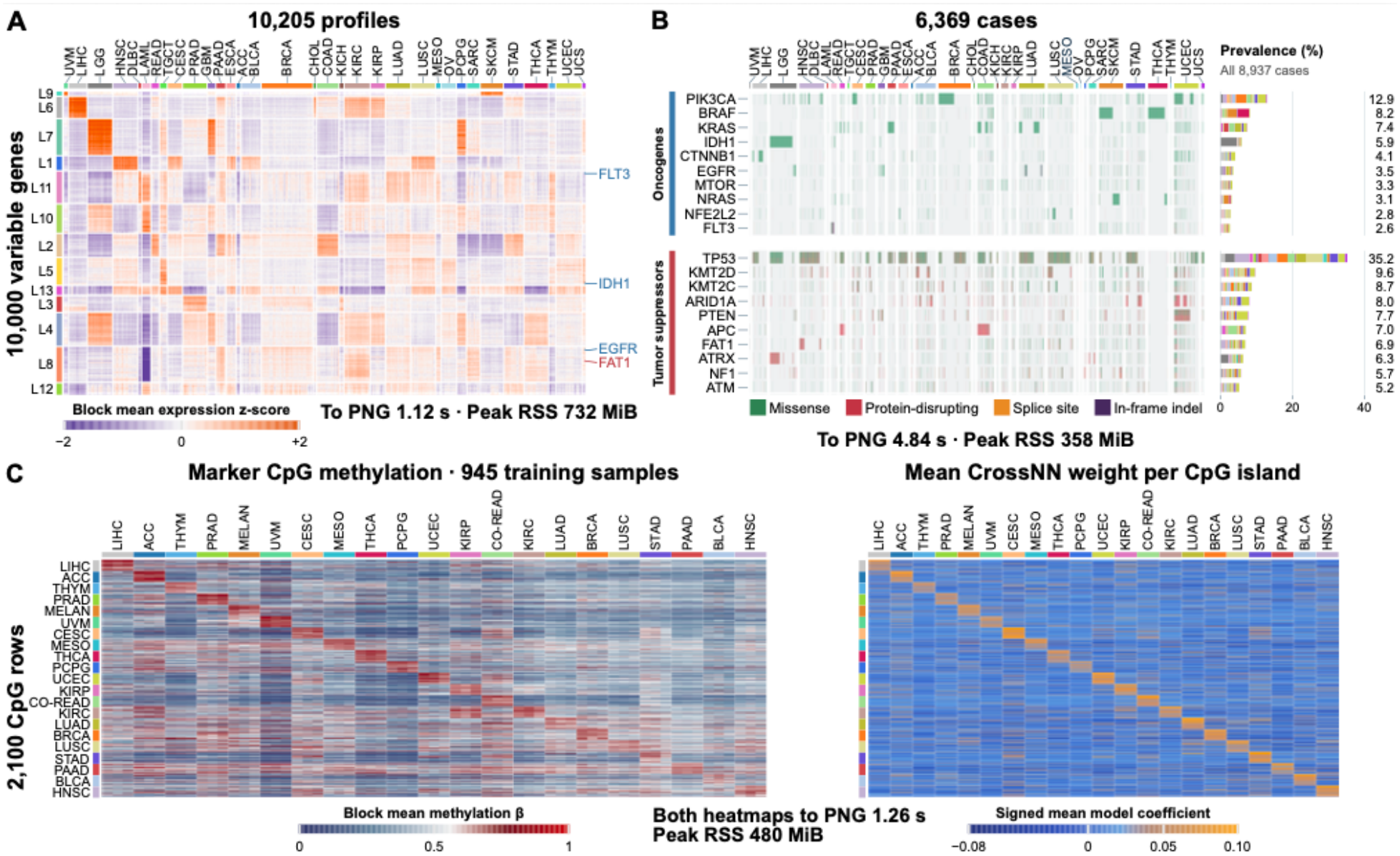
TCGA expression, somatic alterations and CrossNN methylation features. **(A)** Bulk RNA expression for 10,000 high-variance genes across 10,205 TCGA tumour profiles. Columns are grouped by 33 tumour types and rows by 13 Leiden gene clusters. Expression is standardized within each gene and averaged in blocks of up to 16 genes by 16 profiles within group boundaries. Colours span z-scores from −2 to +2. Right-hand labels mark the blocks containing four genes also shown in B. **(B)** OncoPrint of the ten most prevalent oncogenes and ten most prevalent tumour suppressors in the curated driver set. The display includes the 6,369 cases with a qualifying alteration in at least one of the 20 genes. Alteration classes are missense, protein-disrupting, splice site and in-frame indel. Stacked bars show the percentage of all 8,937 eligible cases altered in each gene, coloured by tumour type. **(C)** Methylation and frozen CrossNN model coefficients for the top 100 positively weighted CpG probes per class across 21 TCGA-matched classes. The left heatmap shows mean methylation β values for groups of 15 training samples within each class, from a balanced set of 945 samples. The right heatmap shows the mean signed model coefficient across modelled CpGs probe for every class. The runtime and peak memory printed for C summarize the production of both heatmaps from loaded inputs to PNG.

We further explored the application of TileSig to the interpretation of machine learning-based cancer classification models using DNA methylation profiles and model coefficients from CrossNN^28^. We selected 100 positively weighted CpG probes for each of the 21 tumor types shared between CrossNN and TCGA and visualized their methylation profiles across 945 training samples (**Fig1C**). By displaying these profiles alongside the corresponding signed model coefficients summarized at the CpG probe level, TileSig facilitated the comparison of tumor-associated methylation signatures with the molecular features contributing to cancer classification (heatmaps exported 1.26s). To further highlight the capabilities of TileSig, we generated the CpG methylation heatmap for the Heidelberg CNS tumor methylation reference cohort^28,29^, encompassing 100k most variable sites and 2,801 samples (**FigS2**), which was generated in 4.38s. Collectively, these examples demonstrate the versatility of TileSig in visualizing heterogeneous molecular measurements, categorical genomic alterations, and derived computational features within a common framework.

### Atlas-scale visualization of single-cell transcriptomic and epigenomic landscapes

To evaluate the utility of TileSig for single-cell genomics, we analyzed transcriptomic and chromatin accessibility profiles from unpaired single-cell profiling from developing human fetal lung cells^22^. We generated coordinated heatmaps of 9,820 genes across all 71,752 scRNA-seq cells and scATAC-seq-derived gene activity profiles for all 100,940 cells, collectively representing approximately 1.7 billion matrix entries (**Fig2A**). Genes were organized into 12 modules using the integrated clustering functionality of TileSig, and cells were grouped according to their annotated cellular identities. By preserving the organization of gene modules and cellular lineages across both molecular modalities, the coordinated heatmaps facilitated the identification of similarities and differences in family-associated patterns across assays. Despite the large dimensions of the underlying matrices, image export to PNG was completed in 8.39s for both transcriptomic and gene activity heatmaps. As additional benchmarking, we generated a similar scRNA and scATAC gene score heatmap derived from multiome data of lung samples^23^, encompassing 114k paired single cells and 9,450 genes (**FigS3**). The signal pattern observed in the two heatmaps demonstrated high concordance among cells, where the heatmap generation needed 11.31 seconds.

In addition to conventional feature-by-sample matrices, TileSig enables the visualization of position-resolved genomic signals. TileSig aligned chromatin accessibility profiles from 12 cell families to the RNA-derived gene order (**Fig2B**). A merged peak overlapping the annotated promoter provided a common anchor for 9,542 of 9,820 genes. The heatmaps show family-specific deviations from the mean across the 12 families in 100-bp bins over ±2.5 kb around each peak midpoint. The median time from loaded inputs to PNG export for all 12 heatmaps was 3.16 s.

We subsequently examined chromatin accessibility heterogeneity within the epithelial compartment by visualizing signal profiles surrounding 10,000 ranked accessible genomic regions across 15 epithelial cell subtypes (**Fig2C**). Grouping genomic regions according to the subtype with the strongest fitted accessibility signal revealed both subtype-associated and shared regulatory patterns among differentiated epithelial populations and developmental progenitors. The full heatmap was exported to PNG in 3.6s. Together, these analyses demonstrate that TileSig can accommodate both atlas-scale single-cell matrices and position-resolved genomic signal profiles, enabling the exploration of molecular heterogeneity across different biological scales without subsampling cells.

**Figure 2.**
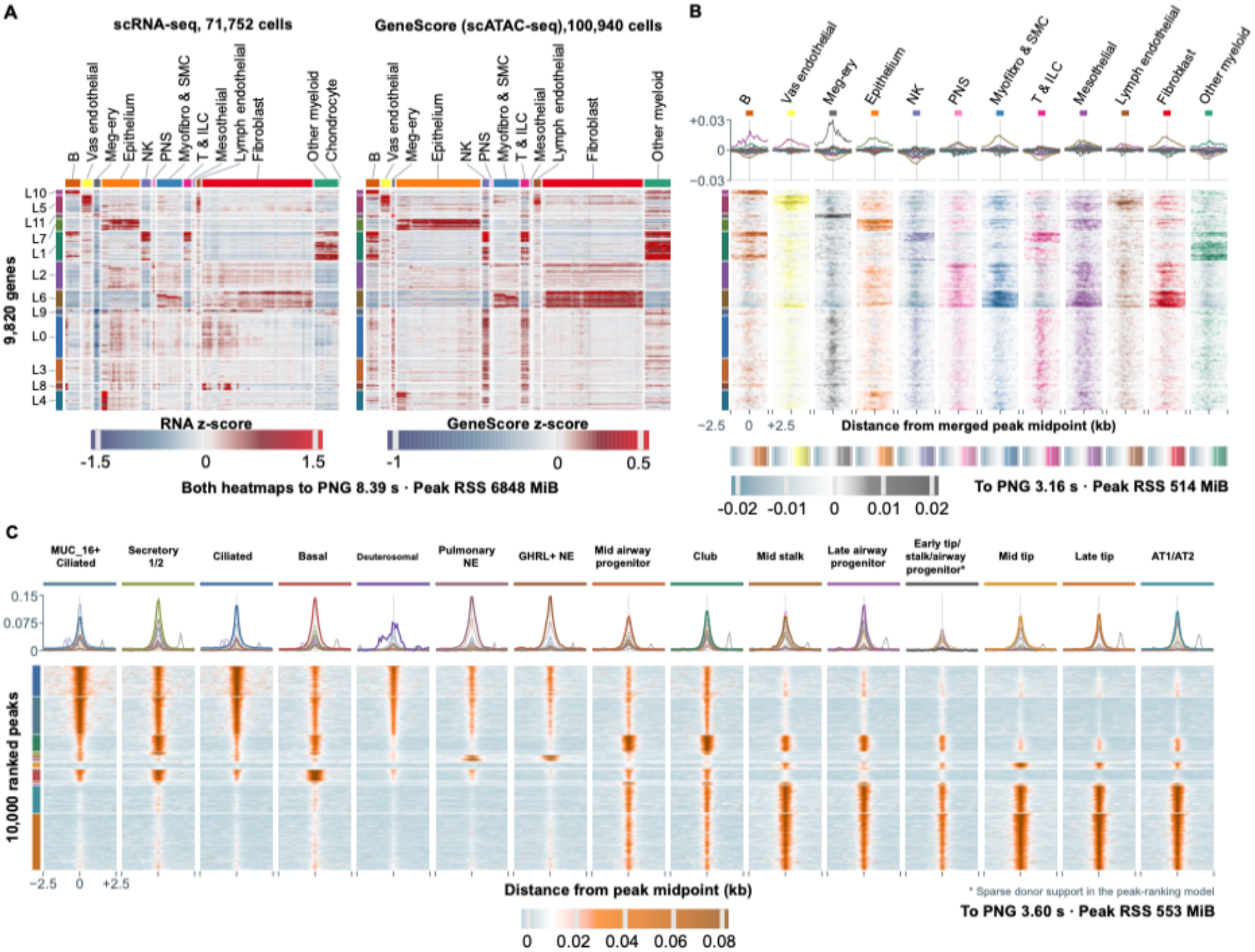
Coordinated views of human fetal lung RNA and chromatin accessibility. **(A)** RNA expression in 71,752 cells and ATAC-derived GeneScores in 100,940 cells for 9,820 shared genes. Each assay is standardized by gene across its own cells. The heatmaps share the order of 12 RNA-derived Leiden gene modules and use assay-specific cell ordering and family annotations. BlockMean aggregates up to 16 genes by 128 cells within the group boundaries. **(B)** Promoter-associated accessibility for 12 cell families, aligned to the gene order in A. Each track shows deviation from the equal-weight mean across the 12 family profiles for the same gene and bin. Signal is displayed in 50 bins of 100 bp over ±2.5 kb around the midpoint of each selected promoter-associated merged peak. Curves above the heatmaps summarize the gene modules. **(C)** ReadsInTSS-normalized accessibility across 15 epithelial subtypes at the 10,000 ArchR PeakMatrix intervals selected by a donor-adjusted differential accessibility ranking. Coverage is shown over ±2.5 kb around each interval midpoint in 50 bins of 100 bp. Intervals are grouped by the subtype with the highest fitted signal, ordered by test rank within each group, and averaged in blocks of up to 16 rows. The curves above each heatmap summarize the peak groups, with the group corresponding to that subtype emphasized. The asterisk denotes sparse donor support for the early tip/stalk/airway progenitor subtype. Each performance label covers all heatmaps in its panel.

### Computational performance of TileSig

We benchmarked TileSig against ComplexHeatmap^4,5^ and PyComplexHeatmap^7^ using synthetic and experimentally derived biological matrices (**Table 1, FigS4**), and performance when exporting to PDF or SVG formats (**Table S1**). For a synthetic matrix comprising 100 million values, TileSig generated and exported a PNG heatmap in 1.33s, compared with 20.53s and 87.74s for PyComplexHeatmap and ComplexHeatmap, respectively. For the fetal lung RNA matrix of 10,000 genes and 71,752 cells, median times from loaded inputs to PNG export, including within-group Ward ordering of genes, were 5.85s for TileSig, 330.76s for PyComplexHeatmap and 588.74s for R ComplexHeatmap.

**Table 1.** Runtime, peak memory consumption, and output file size for representative heatmap workloads. Computational performance was evaluated using a synthetic matrix (10,000 × 10,000 entries) and a human fetal lung scRNA-seq dataset (10,000 genes × 71,752 cells). Execution times were measured from preloaded matrices to completion of PNG export. Values in parentheses indicate fold differences relative to TileSig.

| **Output / setting** | **Measurement** | **TileSig** | **PyComplexHeatmap** | **R ComplexHeatmap** |
|---|---|---|---|---|
| **Synthetic PNG** |  |  | 10,000 × 10,000 · full input · medians of 3 runs |  |
| PNG · full matrix | Loaded to PNG (s) | **1.331** | 20.525 (15×) | 87.742 (66×) |
|  | Peak RAM (GiB) | **0.69** | 10.20 (15×) | 14.98 (22×) |
|  | File size (MiB) | **9.57** | 11.28 (1.2×) | 9.96 (1×) |
| **Fetal lung RNA** |  |  | 10,000 × 71,752 · individual cells |  |
| PNG · individual cells | Loaded to PNG (s) | **5.85** | 330.76 (57×) | 588.74 (100×) |
|  | Peak RAM (GiB) | **13.74** | 45.45 (3.3×) | 15.63 (1.1×) |

Under matched block-mean aggregation and raster export settings, TileSig generated PDF and SVG outputs for a matrix of 100 million values in 1.67s and 0.82s, respectively. TileSig also successfully completed full-vector PDF and SVG exports, although these produced larger files. PyComplexHeatmap used less peak memory and produced smaller files than TileSig in both raster export formats.

Block aggregation summarizes local mean values and can attenuate signals confined to a few entries or varying within a block. In the synthetic control, the RMSE of centre sampling and BlockMean against reference pixel-area means varied with signal period (**FigS1C**). Runtime, peak memory and file size depended on the workload and export settings.

## Conclusion

The increasing scale of modern molecular datasets necessitates visualization frameworks that enable rapid and flexible exploration of complex biological landscapes. TileSig substantially reduces the computational burden associated with large-scale heatmap generation by integrating high-performance rendering, automatic matrix ordering, and resolution-aware numerical representation. By reducing visualization times from minutes to seconds, TileSig facilitates a more interactive approach to exploratory data analysis, allowing researchers to rapidly investigate alternative molecular signatures, biological groupings, and visualization strategies. Together with its support for diverse molecular data types, coordinated multi-panel visualization, and integration into R and Python workflows, TileSig provides a versatile framework for the exploration and presentation of increasingly complex single-cell and multi-omics datasets.

## Author Contributions

Bence Gatyás (Conceptualization, Methodology, Writing), Kolos Nemes (Methodology, Visualization, Writing), Alexandra Á. Benő (Visualization, Data curation, Writing), Gabriella Mihalekné Fűr (Visualization, Data curation, Writing), Nikolett Szabó (Visualization, Data curation, Writing), Éva Magó (Visualization, Data curation, Writing), Petronella Goór-Topolcsányi (Visualization, Data curation, Writing), Lőrinc S. Pongor (Visualization, Data curation, Writing, Supervision, Funding Acquisition).

## Acknowledgements

The study utilized the high-performance computer capabilities of the PULI HPC cluster at HCEMM.

The authors used ChatGPT model GPT-6 (OpenAI) to assist with phrasing and language refinement during manuscript preparation. All scientific content, data analysis, figure creation, and the initial manuscript draft were carried out by the authors, who also thoroughly reviewed and revised all text.

## Data availability

The TCGA PanCancer data was obtained from https://gdc.cancer.gov/about-data/publications/pancanatlas. The DNA methylation profiles from crossNN were obtained through Zenodo (https://doi.org/10.5281/zenodo.14006255). The fetal lung dataset was obtained from https://www.lungcellatlas.org/ and ArrayExpress under accession E-MTAB-11266 (scATAC datra). The scRNA and scATAC of lung samples was obtained from GEO under accession GSE241468.

## Code availability

TileSig is on PyPi (https://pypi.org/project/tilesig/). Detailed manual and examples are available at https://tilesig.hcemm.eu/. The Github page for TileSig is available at https://github.com/HCEMM/TileSig (made available upon review).

## Supplementary figure legends

**Figure S1. Comparison of resolution-aware heatmap visualization strategies**. (A) Visualization of a synthetic matrix comprising 10,000 × 10,000 numerical values at a fixed heatmap resolution of 2,048 × 2,048 pixels using TileSig, PyComplexHeatmap, and ComplexHeatmap. The matrix contains broad-scale signal patterns, localized structures, fine-scale periodic features, and random noise. All heatmaps use identical matrix ordering and color limits. (B) Enlarged view of the original matrix region and its corresponding 48 × 16 output pixels generated using centre sampling, block-mean aggregation (BlockMean), and area-weighted averaging. Panels A and B use the original input. Differences between renderings reflect both resampling geometry and the stage at which values are clipped to the colour limits. (C) Computational performance and numerical fidelity evaluated on a rescaled copy of the same matrix, with all values within the unchanged colour limits. Execution time and peak resident set size (RSS) represent medians of three independent processes. Numerical root-mean-square error (RMSE) was calculated relative to reference area-weighted means, while RGB RMSE was evaluated using 8-bit color channel intensities. Numerical RMSE is not reported for methods without an accessible scalar output grid. The line plot shows numerical RMSE across increasing sinusoidal signal periods, evaluated over eight phase offsets, with mean and minimum–maximum values. ComplexHeatmap block-mean visualization was performed using supplied aggregated numerical values.

**Figure S2. Heatmap of 100k most variable sites in 2**,**801 samples from the Heidelberg CNS tumor methylation reference cohort**.

**Figure S3. Coordinated view of human lung samples RNA and chromatin accessibility. Heatmap of scRNA (left) and GeneScore activity (right) of paired multiome lung cells**.

**Figure S4. Computational performance and scalability of TileSig compared with PyComplexHeatmap and ComplexHeatmap**. (A) Comparison of PNG generation time, peak resident set size (RSS), and output file size using synthetic square matrices ranging from 10 × 10 to 10,000 × 10,000 entries. Matrices were visualized in their original order using a fixed heatmap resolution of 2,048 × 2,048 pixels. (B) Comparison of execution time, peak memory consumption, and output file size for raster-based and full-vector PDF and SVG exports of a 10,000 × 10,000 synthetic matrix. Raster-based exports used matched block-mean aggregation settings. Crosses indicate incomplete exports terminated upon reaching the predefined 55 GB resource limit, accounting for both process memory and temporary output. (C) Computational performance using human fetal lung scRNA-seq data comprising 10,000 genes and increasing numbers of columns, ranging from aggregated profiles to the complete dataset of 71,752 individual cells. Total visualization time, within-group Ward clustering and reordering time, and peak RSS are shown. All execution times were measured from preloaded matrices to completion of file export, excluding initial data loading and upstream preprocessing. Benchmarks were performed using CPU-based implementations.

## Supplementary table legend

**Table S1. Computational performance of raster and full-vector PDF and SVG exports**. Each package, format and body representation was tested in three fresh processes using the same 10,000 × 10,000 synthetic matrix. Completed values are medians, with memory summarized as the median of per-run peaks. Raster workflows include calculation of a shared 2,048 × 2,048 block-mean grid and disk export at 72 dpi. Full-vector workflows retain the entire cell grid and use RAM-backed output. A dagger marks settings where all three attempts were stopped by the resource limit. Completed export times and final file sizes are unavailable for these settings.

## References

1. Hoadley, K. A. et al. Cell-of-Origin Patterns Dominate the Molecular Classification of 10,000 Tumors from 33 Types of Cancer. Cell 173, 291–304.e6 (2018).

2. Tabula Sapiens Consortium* et al. The Tabula Sapiens: A multiple-organ, single-cell transcriptomic atlas of humans. Science 376, eabl4896 (2022).

3. Sikkema, L. et al. An integrated cell atlas of the lung in health and disease. Nat. Med. 29, 1563–1577 (2023).

4. Gu, Z., Eils, R. & Schlesner, M. Complex heatmaps reveal patterns and correlations in multidimensional genomic data. Bioinformatics 32, 2847–9 (2016).

5. Gu, Z. Complex heatmap visualization. iMeta 1, e43 (2022).

6. Nemes, K. et al. SurvSig: Harnessing gene expression signatures to uncover heterogeneity in lung neuroendocrine neoplasms. Comput. Struct. Biotechnol. J. 27, 2574–2583 (2025).

7. Ding, W., Goldberg, D. & Zhou, W. PyComplexHeatmap: a Python package to visualize multimodal genomics data. iMeta 2, (2023).

8. Khomtchouk, B. B., Hennessy, J. R. & Wahlestedt, C. shinyheatmap: Ultra fast low memory heatmap web interface for big data genomics. PLoS One 12, e0176334 (2017).

9. Rawal, O., Lu, R., Gonzalez-Kozlova, E., Gnjatic, S. & Gümüş, Z. H. ClusterChirp: A GPU-accelerated Web Server for Natural Language-Guided Interactive Visualization and Analysis of Large Omics Data. ArXiv (2026).

10. Hao, Y. et al. Dictionary learning for integrative, multimodal and scalable single-cell analysis. Nat. Biotechnol. 42, 293–304 (2024).

11. Virshup, I., Rybakov, S., Theis, F. J., Angerer, P. & Wolf, F. A. anndata: Access and store annotated data matrices. J. Open Source Softw. 9, 4371 (2024).

12. Wolf, F. A., Angerer, P. & Theis, F. J. SCANPY: large-scale single-cell gene expression data analysis. Genome Biol. 19, 15 (2018).

13. Pulli, K., Baksheev, A., Kornyakov, K. & Eruhimov, V. Real-time computer vision with OpenCV. Commun. ACM 55, 61–69 (2012).

14. Harris, C. R. et al. Array programming with NumPy. Nature 585, 357–362 (2020).

15. Virtanen, P. et al. SciPy 1.0: fundamental algorithms for scientific computing in Python. Nat. Methods 17, 261–272 (2020).

16. McKinney, W. Data Structures for Statistical Computing in Python. in 56–61 (2010). doi:10.25080/Majora-92bf1922-00a.

17. Müllner, D. fastcluster : Fast Hierarchical, Agglomerative Clustering Routines for R and Python. J. Stat. Softw. 53, (2013).

18. Ushey, K., Allaire, J. J. & Tang, Y. reticulate: Interface to ‘Python’. Preprint at 10.32614/CRAN.package.reticulate (2025).

19. Halko, N., Martinsson, P. G. & Tropp, J. A. Finding Structure with Randomness: Probabilistic Algorithms for Constructing Approximate Matrix Decompositions. SIAM Review 53, 217–288 (2011).

20. Friendly, M. Corrgrams. Am. Stat. 56, 316–324 (2002).

21. Crouse, D. F. On implementing 2D rectangular assignment algorithms. IEEE Trans. Aerosp. Electron. Syst. 52, 1679–1696 (2016).

22. He, P. et al. A human fetal lung cell atlas uncovers proximal-distal gradients of differentiation and key regulators of epithelial fates. Cell 185, 4841–4860.e25 (2022).

23. Long, E. et al. Context-aware single-cell multiomics approach identifies cell-type-specific lung cancer susceptibility genes. Nat. Commun. 15, 7995 (2024).

24. Granja, J. M. et al. ArchR is a scalable software package for integrative single-cell chromatin accessibility analysis. Nat. Genet. 53, 403–411 (2021).

25. McInnes, L., Healy, J., Saul, N. & Großberger, L. UMAP: Uniform Manifold Approximation and Projection. J. Open Source Softw. 3, 861 (2018).

26. Doherty, P. et al. MACS3: A Peak-calling Platform for Bulk and Single-cell Regulatory Genomics. Genomics Proteomics Bioinformatics http://doi.org/10.1093/gpbjnl/qzag097 (2026) doi:10.1093/gpbjnl/qzag097.

27. Liu, J. et al. An Integrated TCGA Pan-Cancer Clinical Data Resource to Drive High-Quality Survival Outcome Analytics. Cell 173, 400–416.e11 (2018).

28. Yuan, D. et al. crossNN is an explainable framework for cross-platform DNA methylation- based classification of tumors. Nat. Cancer 6, 1283–1294 (2025).

29. Capper, D. et al. DNA methylation-based classification of central nervous system tumours. Nature 555, 469–474 (2018).

