## Supplementary Figure 1 for "TileSig enables rapid atlas-scale heatmap visualization of multi-omics data"

### Resolution-aware heatmap visualization

10,000 × 10,000 values; 2,048 × 2,048 pixels per heatmap body

#### A Original example: visualization strategies

**T1 TileSig**
Centre sampling

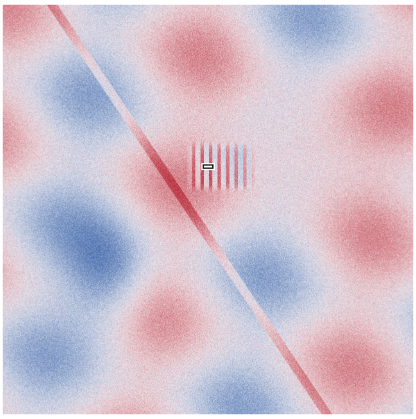

**T2 TileSig**
BlockMean (default)

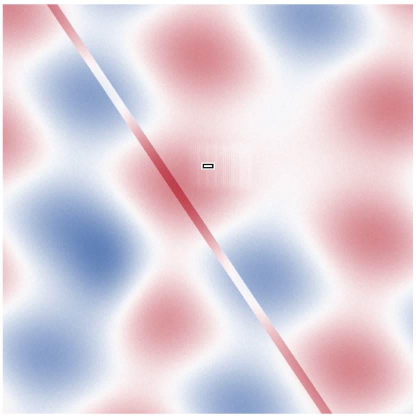

**T3 TileSig**
Area-weighted mean

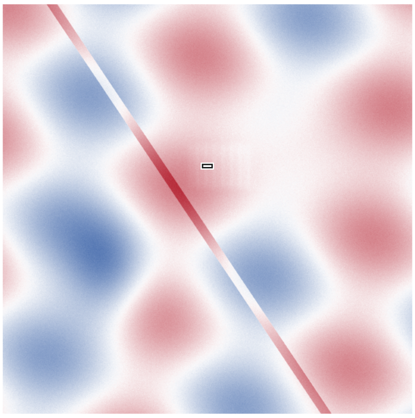

**P PyComplexHeatmap**
Cell-grid rendering

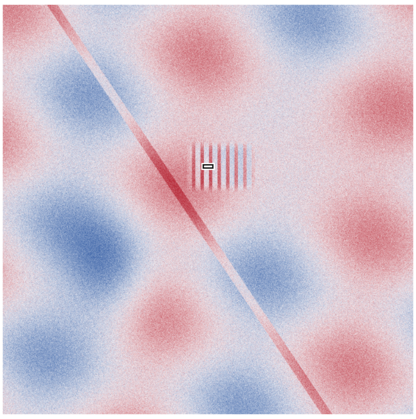

**R1 ComplexHeatmap**
Supplied block means*

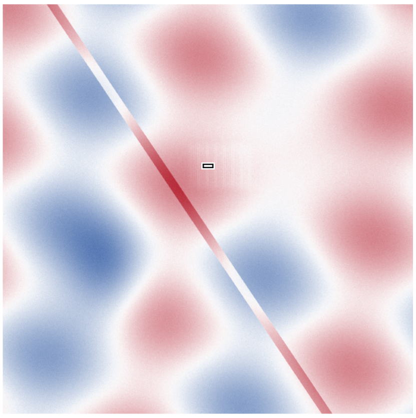

**R2 ComplexHeatmap**
Image resizing: Lanczos

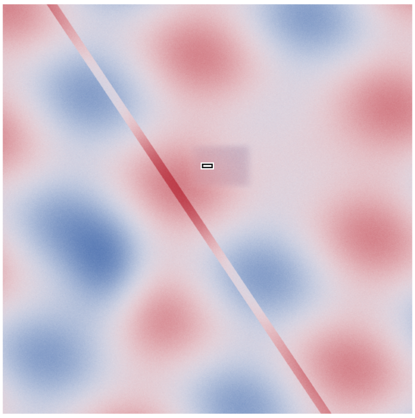

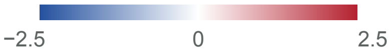


#### B Original values and the matching 48 × 16 output pixels

**Original matrix**
Cells; colour-clipped

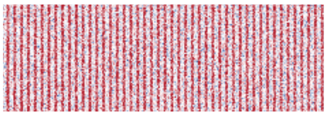

**T1 Centre**
Output pixels

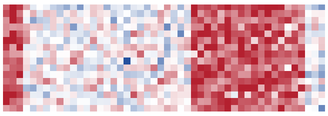

**T2 BlockMean**
Output pixels

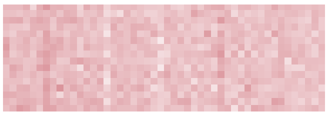

**T3 Area mean**
Output pixels

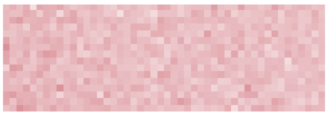

A–B: original homepage input. C: a separate rescaled control, with no active clipping.

#### C Rescaled control: cost and area-mean fidelity

| Mode | Time (s) | Peak RSS (GiB) | Numeric RMSE | RGB RMSE |
| --- | ---: | ---: | ---: | ---: |
| T1 | 1.10 | 1.81 | 0.3090 | 19.06 |
| T2 | 1.63 | 1.83 | 0.0327 | 2.33 |
| T3 | 1.30 | 1.82 | <1e−10 | 0.58 |
| P | 20.56 | 10.15 | — | 19.23 |
| R1* | 6.24 | 1.34 | 0.0327 | 2.31 |
| R2 | 102.93 | 12.87 | — | 8.32 |

Time and RSS: medians of 3 fresh processes.

Numeric RMSE: — = no scalar output grid.

RGB RMSE: 8-bit colour channels (0–255).

*R1: supplied means; native resize defect audited separately.

**Sinusoid RMSE vs period**

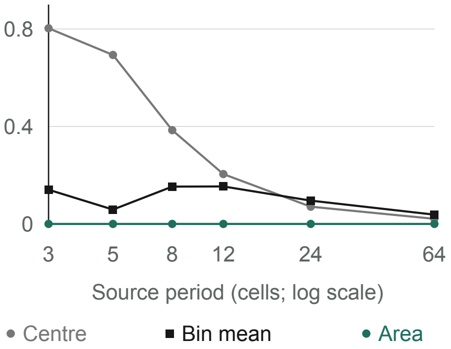


8 phases; mean and min–max
