## Supplementary figures and images for "TileSig enables rapid atlas-scale heatmap visualization of multi-omics data"

### Supplementary Figure 2

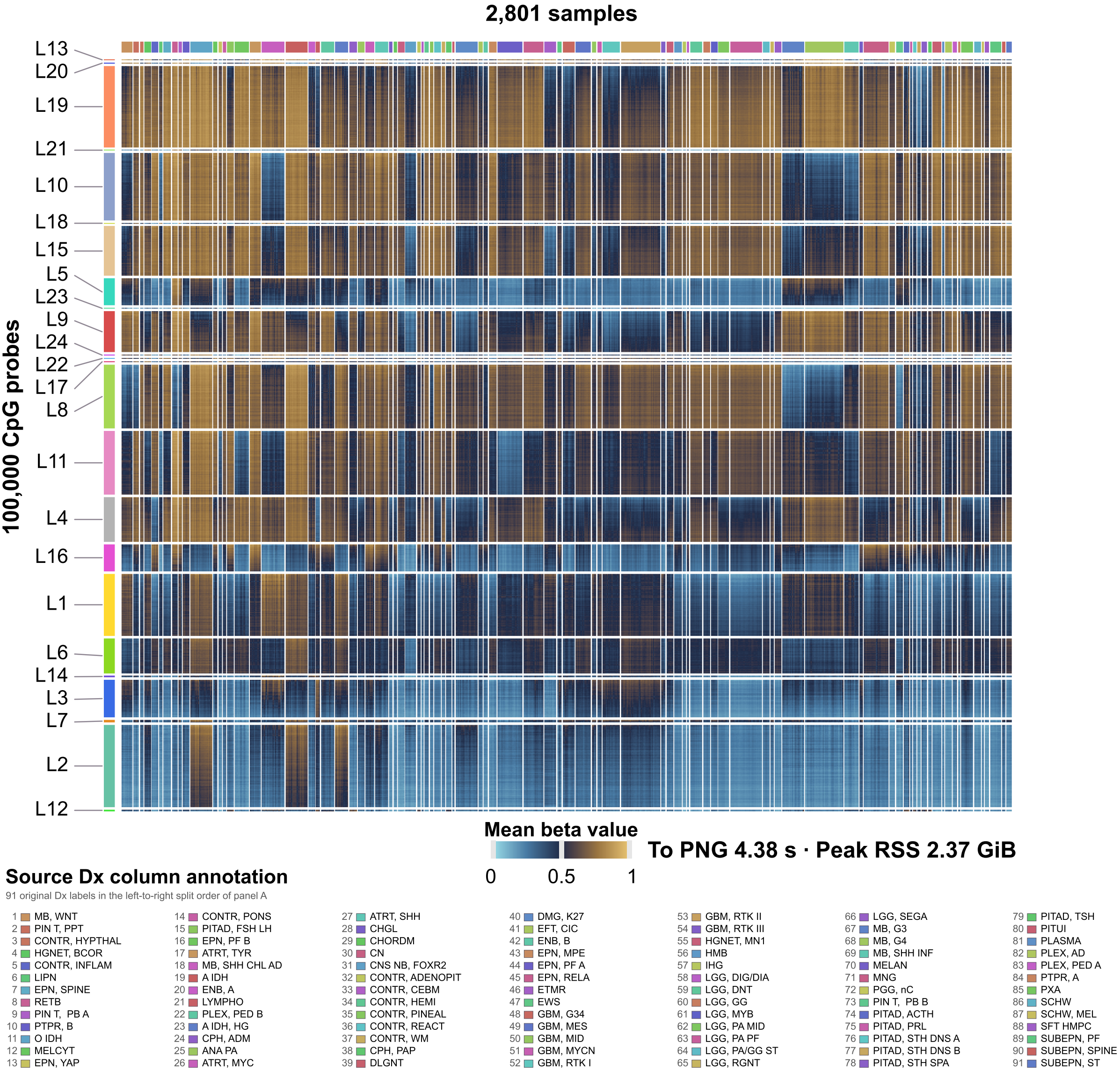

2,801 samples
100,000 CpG probes
L13
L20
L19
L21
L10
L18
L15
L5
L23
L9
L24
L22
L17
L8
L11
L4
L16
L1
L6
L14
L3
L7
L2
L12
Mean beta value
0
0.5
1
To PNG 4.38 s · Peak RSS 2.37 GiB
Source Dx column annotation
91 original Dx labels in the left-to-right split order of panel A
1 MB, WNT
2 PIN T, PPT
3 CONTR, HYPTHAL
4 HGNET, BCOR
5 CONTR, INFLAM
6 LIPN
7 EPN, SPINE
8 RETB
9 PIN T, PB A
10 PTPR, B
11 O IDH
12 MELCYT
13 EPN, YAP
14 CONTR, PONS
15 PITAD, FSH LH
16 EPN, PF B
17 ATRT, TYR
18 MB, SHH CHL AD
19 A IDH
20 ENB, A
21 LYMPHO
22 PLEX, PED B
23 A IDH, HG
24 CPH, ADM
25 ANA PA
26 ATRT, MYC
27 ATRT, SHH
28 CHGL
29 CHORDM
30 CN
31 CNS NB, FOXR2
32 CONTR, ADENOPIT
33 CONTR, CEBM
34 CONTR, HEMI
35 CONTR, PINEAL
36 CONTR, REACT
37 CONTR, WM
38 CPH, PAP
39 DLGNT
40 DMG, K27
41 EFT, CIC
42 ENB, B
43 EPN, MPE
44 EPN, PF A
45 EPN, RELA
46 ETMR
47 EWS
48 GBM, G34
49 GBM, MES
50 GBM, MID
51 GBM, MYCN
52 GBM, RTK I
53 GBM, RTK II
54 GBM, RTK III
55 HGNET, MN1
56 HMB
57 IHG
58 LGG, DIG/DIA
59 LGG, DNT
60 LGG, GG
61 LGG, MYB
62 LGG, PA MID
63 LGG, PA PF
64 LGG, PA/GG ST
65 LGG, RGNT
66 LGG, SEGA
67 MB, G3
68 MB, G4
69 MB, SHH INF
70 MELAN
71 MNG
72 PGG, nC
73 PIN T, PB B
74 PITAD, ACTH
75 PITAD, PRL
76 PITAD, STH DNS A
77 PITAD, STH DNS B
78 PITAD, STH SPA
79 PITAD, TSH
80 PITUI
81 PLASMA
82 PLEX, AD
83 PLEX, PED A
84 PTPR, A
85 PXA
86 SCHW
87 SCHW, MEL
88 SFT HMPC
89 SUBEPN, PF
90 SUBEPN, SPINE
91 SUBEPN, ST

### Supplementary Figure 3

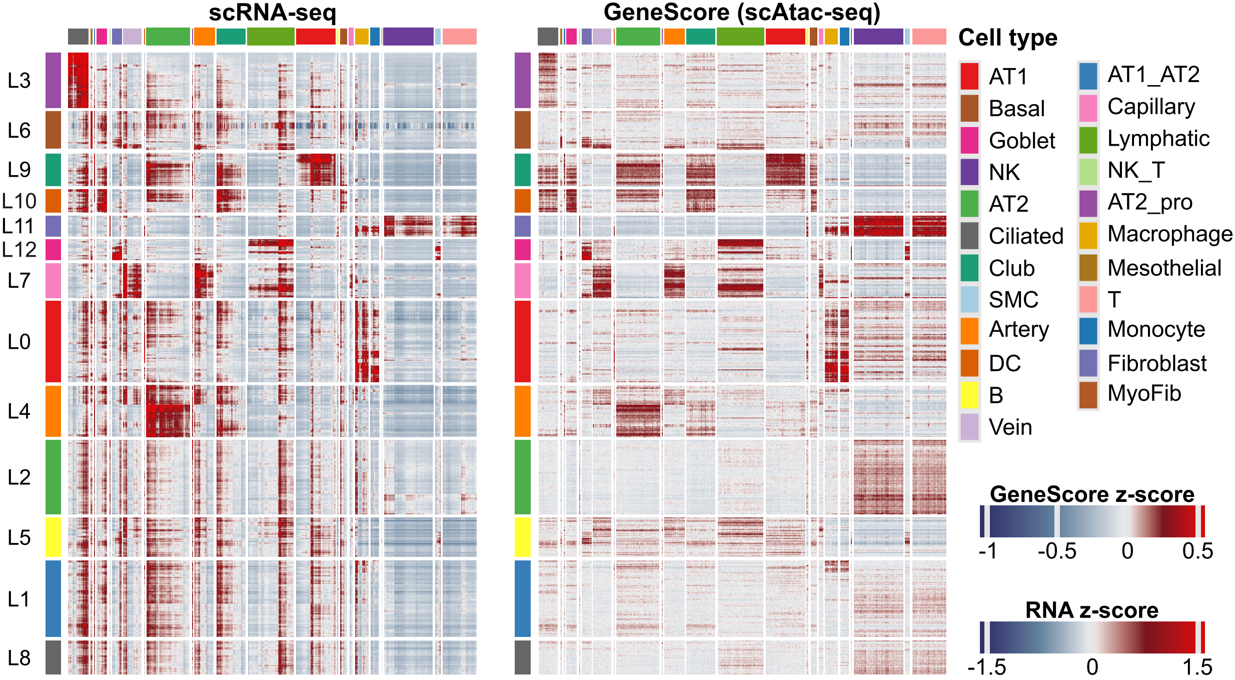


**Both heatmap to PNG 11.31 s · Peak RSS 8.63 GiB**
