## Supplementary Figure 4 for "TileSig enables rapid atlas-scale heatmap visualization of multi-omics data"

### Benchmark workload details

#### A Synthetic PNG scaling

Full matrices in input order · 2,048 × 2,048 px body

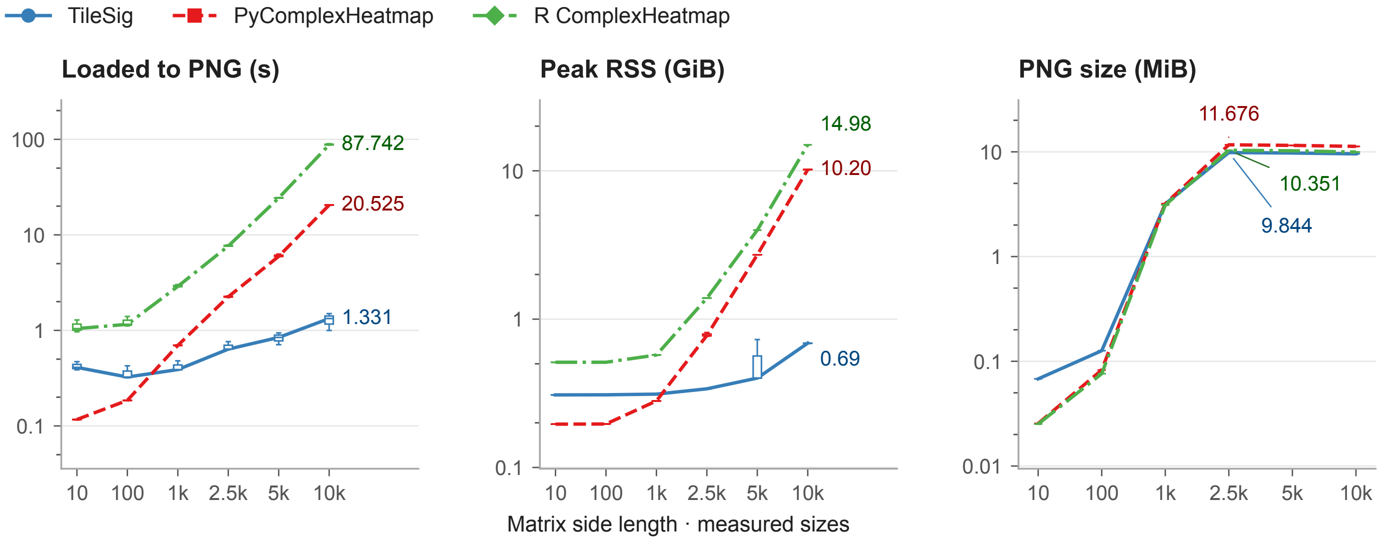



Six square float32 normal matrices; one seed; three runs per size/package.
Log y. Boxes: median/IQR; whiskers: min–max (n = 3). Peak RSS sampled during rendering.

#### B PDF and SVG export performance

10,000 × 10,000 synthetic matrix · 2,048 × 2,048 px heatmap body

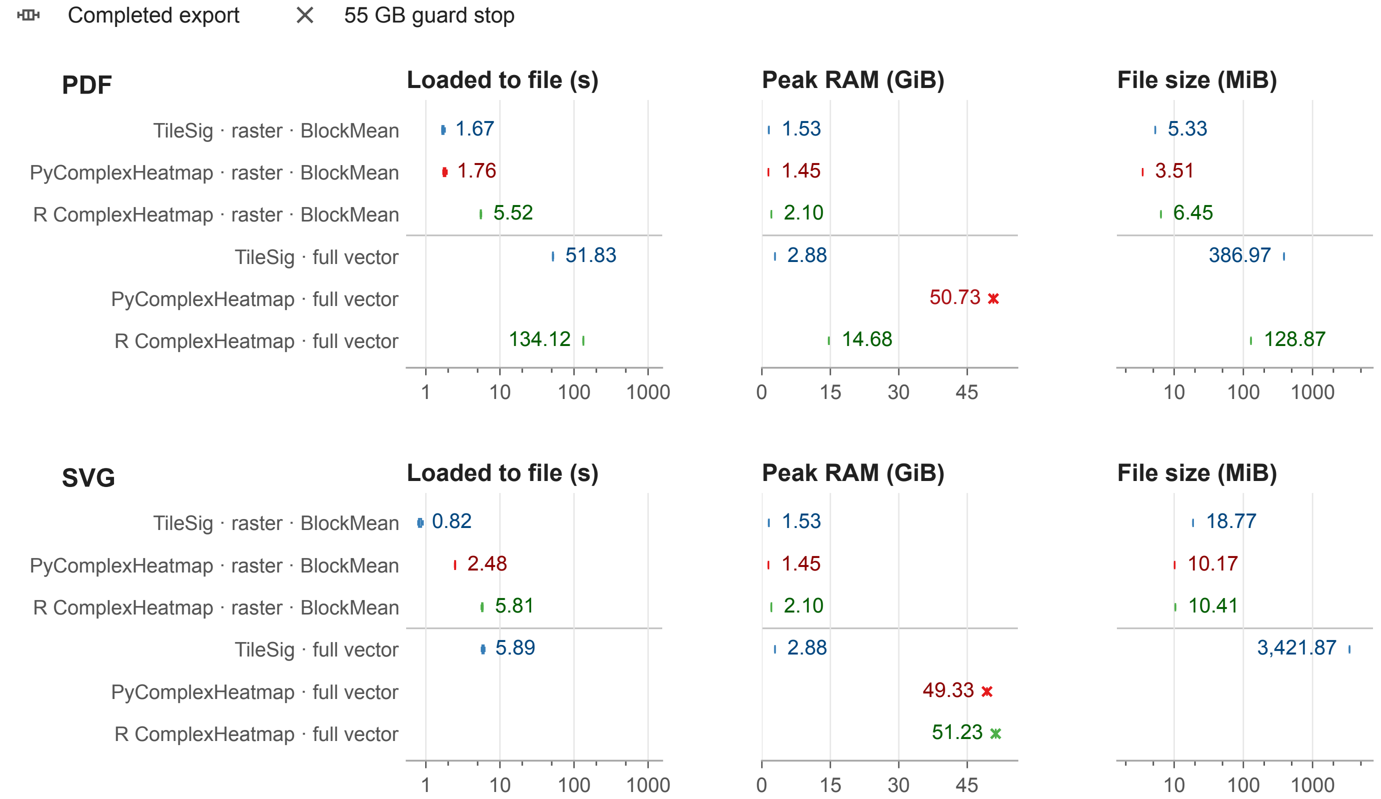



The time and file-size axes are logarithmic. File sizes cover completed exports.
Raster uses matched BlockMean, 72 dpi and disk. Full vector used 72 dpi and RAM-backed output.
Boxes: median/IQR; whiskers: min–max (3 attempts). Crosses: observed RSS at the 55 GB guard.

#### C Fetal lung RNA benchmark

Matched CPU workloads · 10,000 genes · within-split Ward ordering

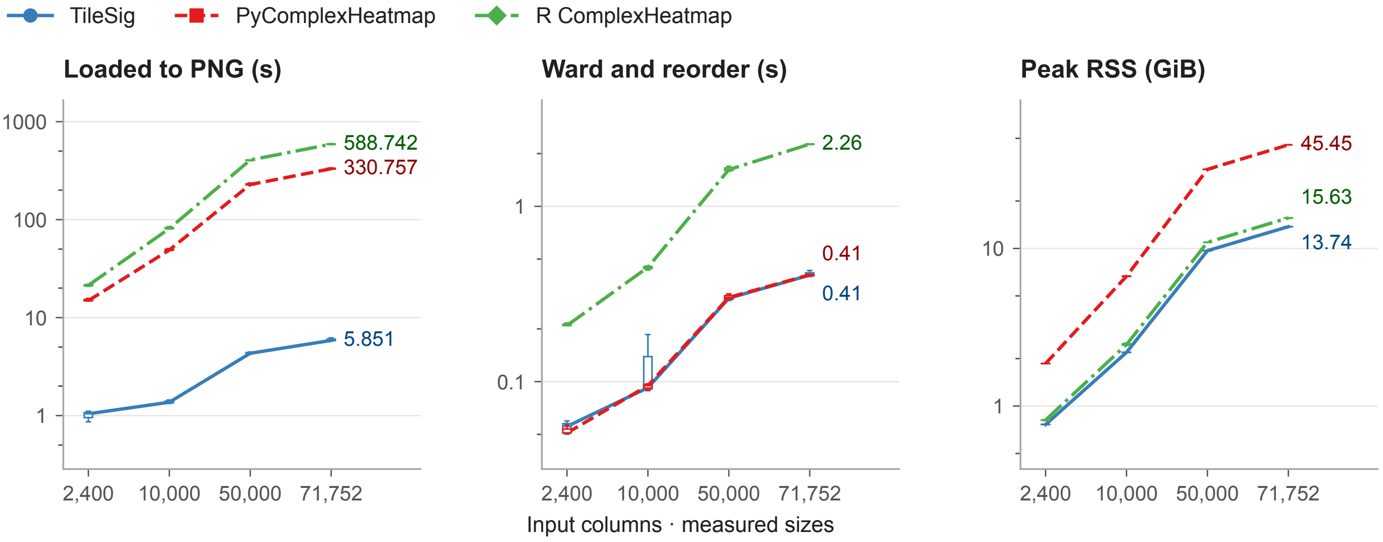



The first three inputs used mean-bin columns. The 71,752-column input used individual cells.
Ward ordering, reindexing, annotations, drawing and PNG encoding are timed. No additional BlockMean was used.
Log y-axes. Boxes: median/IQR; whiskers: min–max (n = 3).
